# Remember to forget: Balancing retention and clearance in working memory

**DOI:** 10.64898/2026.11.28.769887

**Authors:** Heather L Cihak, Zachary P Kilpatrick

## Abstract

Parametric working memory, the ability to hold a continuous stimulus feature like orientation or location over a delay, supports executive control, but its neural mechanisms remain debated. Both persistent neural activity and short-term plasticity have been implicated in maintaining these memories. In delayed estimation tasks, stimulus-tuned neurons form activity bumps in feature space with a delay-period peak that predicts the subject’s response. Yet memory does not reset cleanly between trials, and the mechanisms that steer delay representations leave traces that shape future encoding. Serial biases range from strongly attractive to repulsive across tasks and conditions, suggesting that no single mechanism suffices. Here we develop a model of intertrial dynamics integrating noise-driven clearance, active removal, overwriting, and short-term facilitation. Facilitation echoes prior information alongside activity-based representations, while removal and fluctuations erode this trace. Their balance determines whether serial dependence is attractive or repulsive. By varying removal parameters, the model reproduces the contrast-order asymmetry seen in human orientation judgments, shows that the sign of serial bias is set by the removal mechanism parameters (e.g. timescale or strength) rather than fixed by circuit connectivity, and replicates individual subjects’ serial bias trends.

## Introduction

Working memory allows us to hold and manipulate information across brief delays. Yet even when a task demands attention to new information alone, prior information biases our beliefs and behavior (***Fischer and Whitney, 2014; Bliss et al., 2017;*** Pascucci and Plomp, 2021; ***Fischer et al., 2025***). These serial biases take multiple forms, and depending on task conditions, they can be robustly attractive, drawing estimates toward past stimuli, or repulsive, pushing them away (***Sheehan and Serences, 2022; Fritsche et al., 2020; Pascucci and Plomp, 2021; Fischer et al., 2025***). The sign and magnitude of the bias vary across tasks, delay durations, and populations (***Pascucci et al., 2023***). Such variability suggests serial biases emerge from the interaction of multiple circuit-level processes, and that understanding working memory requires accounting not just for how information is encoded and maintained, but for how it lingers, fades, and distorts subsequent estimates.

The neural basis of serial biases in working memory is now reasonably well understood at the level of single trials. In delayed estimation tasks, neurons tuned to stimulus features sustain localized bumps of persistent activity whose position in feature space encodes the remembered stimulus (***Compte et al., 2000; Wimmer et al., 2014***). Residual synaptic facilitation across the intertrial interval allows latent traces of prior stimuli to be reactivated and bias subsequent encoding (***Barbosa et al., 2020; Papadimitriou et al., 2015; Kilpatrick, 2018; Fischer et al., 2025***). These circuit-level models produce attractive biases for similar successive stimuli and repulsive biases for dissimilar ones, with repulsion arising when a reactivated bump recruits tuned inhibition onto the flanks of the current bump (***Barbosa et al., 2020***). In these models, intertrial dynamics are largely passive, governed by the decay of short-term plasticity or by nonspecific reactivation, and it remains unclear how a circuit could selectively remove a prior memory once it becomes irrelevant. Empirically, however, the sign of serial bias is malleable, since actively removing a memory produces repulsion rather than attraction, and disrupting its maintenance can reverse the bias (***Shan and Postle, 2022; Chen and Bae, 2024; Teng et al., 2022***). Existing circuit-level models do not account for this flexibility (***Pascucci et al., 2023***). What is missing is a mechanistic account of how cortical circuits switch between integrating prior information and removing it as task demands change.

We focus on delayed estimation tasks, in which subjects encode the angular position, orientation, or color of a briefly presented stimulus, maintain it across a delay of several seconds, and report the remembered value at the end of each trial (***Bliss et al., 2017; Pascucci and Plomp, 2021; Curtis et al., 2004***). The bump tracking the remembered feature value wanders stochastically across the delay, predicting within-trial response errors (***Compte et al., 2000; Wimmer et al., 2014; Burak and Fiete, 2012***). Short-term synaptic facilitation provides an additional activity-silent substrate that stabilizes the bump and reduces errors even in the absence of sustained firing (***Mongillo et al., 2008; Barbosa et al., 2020; Kilpatrick, 2018; Boboeva et al., 2024***). This facilitation persists into the intertrial interval, leaving a latent trace that can bias encoding of the next stimulus, and recordings in rodents, monkeys, and humans identify previous-trial information that predicts the following trial’s bias ***Akrami et al. (2018***); ***Barbosa et al. (2020***); ***Fischer et al. (2025***). Whether the trace integrates usefully with incoming information or distorts it depends on how it is removed, a question existing models have not addressed.

Memory clearance between trials involves at least two distinct processes. Passive clearance occurs through the accumulation of neural and synaptic fluctuations during the intertrial interval, degrading residual synaptic traces (***Davis and Zhong, 2017; Lewis-Peacock et al., 2018; Churchland et al., 2010***). Active clearance is more purposeful, triggered by task-relevant cues that signal the irrelevance of prior information or by withdrawing attention from the preceding stimulus, and has been linked to adaptive inhibitory mechanisms that suppress lingering memory representations (***Wang et al., 2019; Lewis-Peacock and Norman, 2014; Shan and Postle, 2022; Lewis-Peacock et al., 2018***). Critically, once neural activity drops to baseline, the memory trace becomes inaccessible to direct readout (***Lewis-Peacock et al., 2018***), yet residual synaptic facilitation can persist as a latent trace capable of biasing subsequent encoding. Our model treats passive and active clearance as separable mechanisms with different timescales and triggering conditions, tracking the transition from active memory representation through latent synaptic trace to full clearance.

We develop a neural circuit model that integrates these intertrial mechanisms within a continuous attractor framework in which the bump’s position and amplitude encode stimulus identity and certainty (***Carroll et al., 2014; Kilpatrick, 2018; Cihak and Kilpatrick, 2024b***), a coding scheme that emerges in networks able to both integrate and store graded inputs, a capacity shared by many circuits (***Seung, 1996; Esnaola-Acebes et al., 2022; Kutschireiter et al., 2023; Khona and Fiete, 2022***). Active removal is implemented as a task-triggered acceleration of the clearance of residual facilitation, switching the circuit between a memory-integrating mode that promotes serial attraction and a memory-resetting mode that produces repulsion or cancels bias altogether. We derive low-dimensional descriptions of bump amplitude and phase dynamics that yield tractable predictions for forgetting timescales and trial-sequence statistics, connecting circuit-level mechanisms directly to behavioral response distributions. The model reproduces the contrast-order asymmetry reported by ***Pascucci et al. (2019***) and shows that serial bias is not a fixed property of working memory but a tunable signature of how a circuit balances stability against clearance.

## Results

### Bump attractor model with facilitation and active removal

To capture the interaction between maintenance and clearance we model working memory in a recurrent cortical circuit in which tuned excitation and broad inhibition sustain a localized bump of persistent activity whose position encodes the remembered feature (***Compte et al., 2000; Wimmer et al., 2014***). A continuum description of the circuit (***Amari, 1977; Camperi and Wang, 1998; Laing and Chow, 2001***) allows us to explicitly predict how memory performance is shaped by the timescales of facilitation and resource depletion (Materials and Methods).

Neural activity *u*(*x, t*) is defined over a periodic feature space *x* ∈ [−*π, π*] and evolves on the fast timescale of population firing, with two synaptic variables that stabilize and clear the representation on slower timescales

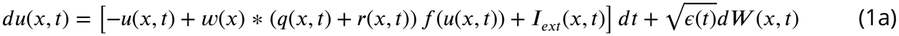

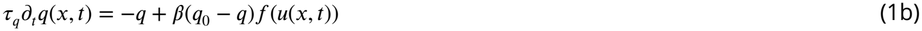

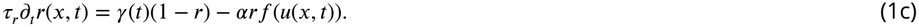

A cue generates an activity bump that recurrent excitation and lateral inhibition sustain, while the two synaptic variables modulate its stability (***Figure 1***A). Active populations accumulate short-term facilitation (*q*), which saturates toward a resource ceiling over seconds and outlasts the activity that produced it, leaving the silent trace that carries information between trials. In contrast, a depleting presynaptic resource pool (*r*) stays replenished at rate *γ*(*t*), which is large while the task demands maintenance, and reduced once the response ceases this demand, since residual firing continues to consume resources that are no longer restocked (***Figure 1***B). Vesicle recruitment is calcium- and activity-dependent, accelerating under sustained drive and slowing at rest (***Neher and Sakaba, 2008; Wang and Kaczmarek, 1998; Dittman and Regehr, 1998***), and we assume that engagement with the task sustains this drive, so restocking is not needed during the intertrial interval. Standard descriptions combine similar opposing synaptic plasticity mechanisms like facilitation and depression multiplicatively (***Tsodyks et al., 1998; Mongillo et al., 2008***), but the facilitation and clearance mechanisms here are recruited over largely separate epochs, so their sum accurately approximates their joint effect on synaptic efficacy (Materials and Methods).

**Figure 1.**
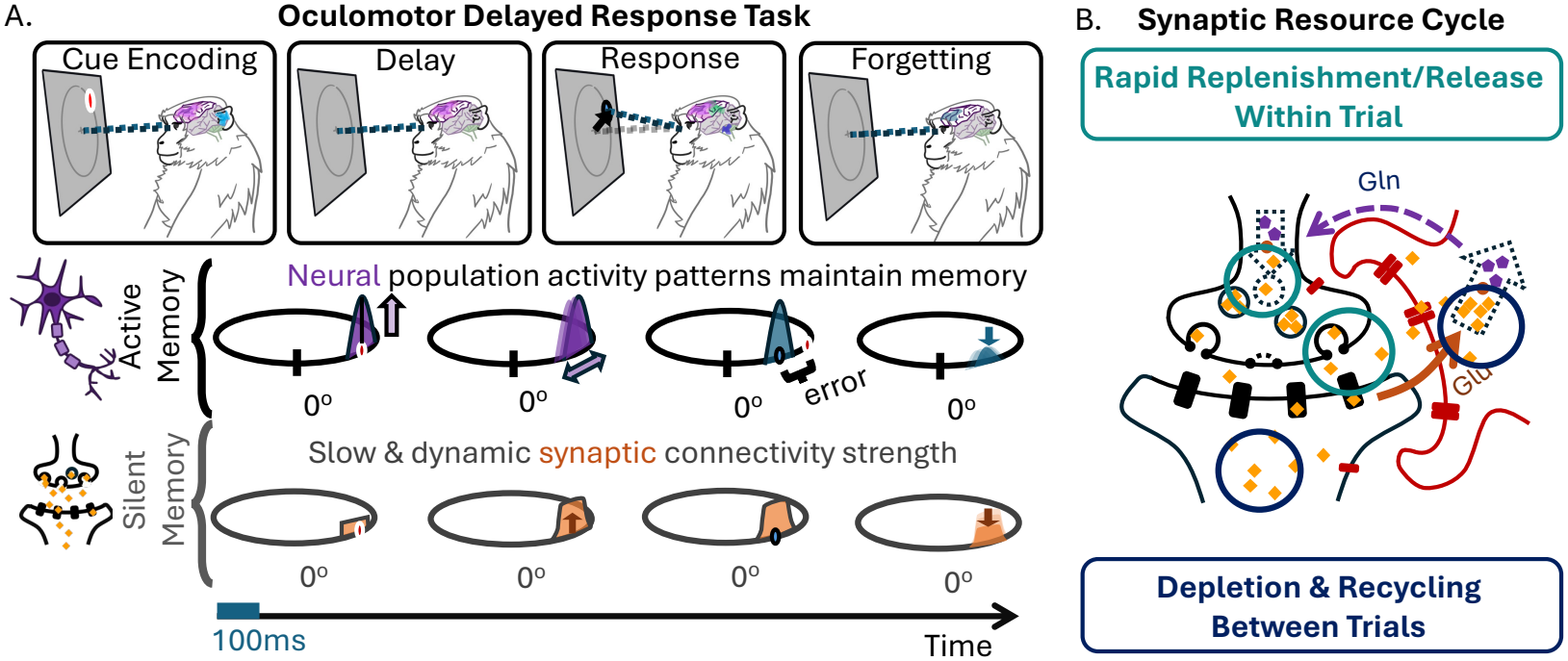
**A**. (Top row) Schematic of the stages of an oculomotor delayed response task. (Middle row) Bump of neural activity encoding the memory, as it evolves through each stage pictured in the top row. (Bottom row) The corresponding facilitation or silent memory trace. Approximate timescales are indicated; trials last on the order of seconds. **B**. Encoding is driven by rapid replenishment and the saturation of synaptic resources which sustain elevated firing rates and strengthened connectivity between neurons. Removal is triggered by the response so that replenishment halts, and resources deplete and recycle in preparation for the next trial.

Working memories are graded, and their quality depends on how strongly stimuli drive encoding (***Ma et al., 2014***). Recall precision rises with display duration, which reflects a limit on how fast information enters memory rather than on how faithfully it is held (***Bays et al., 2011***). Delay-period firing in prefrontal and collicular circuits is likewise graded, scaling with the remembered value and its certainty (***Romo et al., 1999; Basso and Wurtz, 1998***). A circuit can produce such grades if stable firing states coexist at several levels, whether from the intrinsic properties of individual neurons (***Egorov et al., 2002***) or from interactions across the network (***Koulakov et al., 2002; Goldman et al., 2003; Khona and Fiete, 2022***). We model this effect as a staircase firing rate rather than a sigmoid, so a population tuned to the same feature can settle into any of several stable levels of activity, from silence to a strongly encoded memory (***Figure 2***A). The bump’s position therefore represents the remembered feature and its amplitude represents strength or certainty, so the same feature can be held in mind weakly or firmly (***Carroll et al., 2014; Cihak and Kilpatrick, 2024b***). Each level leaves its own synaptic footprint, a facilitation profile *Q*_*i*_ and a removal profile *R*_*i*_ (***Figure 2***B,C), and these footprints outlast the trial and shape how the next memory is encoded.

**Figure 2.**
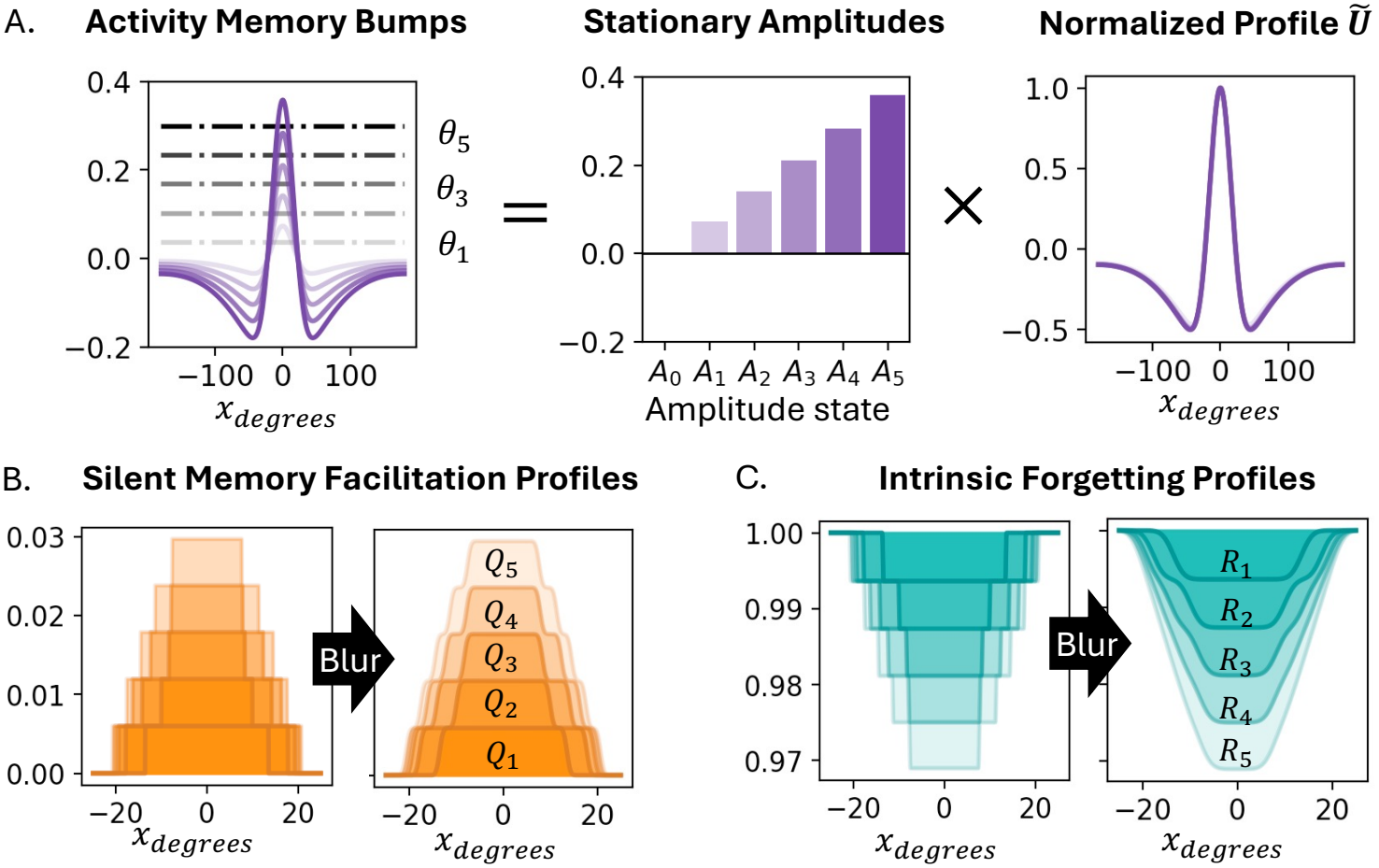
Stationary activity and synaptic profiles. **A**. Stationary bump solutions factor into a stable amplitude state *A*_*i*_ and a common normalized profile *Ũ* with unit peak. Dashed lines mark the maximal firing thresholds *θ*_*k*_ crossed by the bump with amplitude *A*_*i*_. **B, C**. The facilitation profile *Q*_*i*_ and removal profile *R*_*i*_ left by each of the five nonzero amplitude states, shown without noise (left) and with the smoothing that noise induces (right). Because both variables act on slower timescales than the activity, they determine a slowly evolving and blurring potential (***Kilpatrick, 2018***) the bump location wanders along during the delay. Parameters are as in ***Table 1***.

The timescale separation between the fast activity and the slow synaptic resource variables allows us to reduce the full system to two quantities: the amplitude of the activity bump, which sets the strength of the memory, and its position (or phase), which is the remembered feature value. Encoding drives the amplitude upward, a strong memory is retained stably through the delay, while intertrial fluctuations drive it downward to baseline. The amplitude thus steps between a few discrete levels rather than fading smoothly (***Figure 3***B). How far down the amplitude falls depends on the strength of intertrial fluctuations perturbing the persistent activity trace, much as a drawing survives or vanishes depending on how vigorously an etch-a-sketch is shaken (***Figure 3***A).

**Table 1.** Common Model and numerical parameters for *Equation 1*. Times are in milliseconds; the model’s time unit is the membrane timescale of 10 ms. Any changes to parameters are noted in figure captions.

| **Parameter** | **Definition** | **Value** |
|---|---|---|
| *x* | Domain | [−*π*, *π*] (plotted as [−180, 180] degrees) |
| *dx* | Spatial increment | 2*π*/*n*, *n* = 2<sup>13</sup> + 1 |
| *dt* | Time step | 0.1 ms |
| *A<sub>E</sub>* | Excitatory amplitude | 1.5 |
| *A<sub>I</sub>* | Inhibitory amplitude | 0.5 |
| *κ<sub>E</sub>* | Excitatory footprint (von Mises concentration) | 20 |
| *κ<sub>I</sub>* | Inhibitory footprint (von Mises concentration) | 1 |
| *M* | Fourier modes | 20 |
| *N* | Firing rate steps | 5 |
| ***θ*** | Firing thresholds | [0.035, 0.1, 0.165, 0.234, 0.298] |
| *A*<sub>cue</sub> | Cue amplitude | 2 |
| *a<sub>c</sub>* | Cue halfwidth | 0.02 (≈ 1.15 degrees) |
| *s<sub>c</sub>* | Cue offset | 0.02 |
| *τ<sub>q</sub>* | Timescale of facilitation | 1000 ms |
| *τ<sub>r</sub>* | Timescale of removal | 200 ms |
| *q*<sub>0</sub> | Max strength of facilitation | 3 |
| *β* | Rate of facilitation | 0.01 |
| *α* | Rate of removal | 0.032 |
| *γ*<sub>on</sub> | Recharge rate, task engaged | → ∞ (switch limit) |
| *γ*<sub>off</sub> | Recharge rate, task disengaged | 1 |
| *ϵ*<sub>trial</sub> | Noise strength, trial | 0.001 |
| *ϵ*<sub>inter</sub> | Noise strength, intertrial | 0.0075 |
| *κ*<sub>ℱ</sub> | Noise filter footprint (von Mises concentration) | 10 |
| *A*<sub>ℱ</sub> | Noise filter amplitude | 1/(2*π*) |

**Figure 3.**
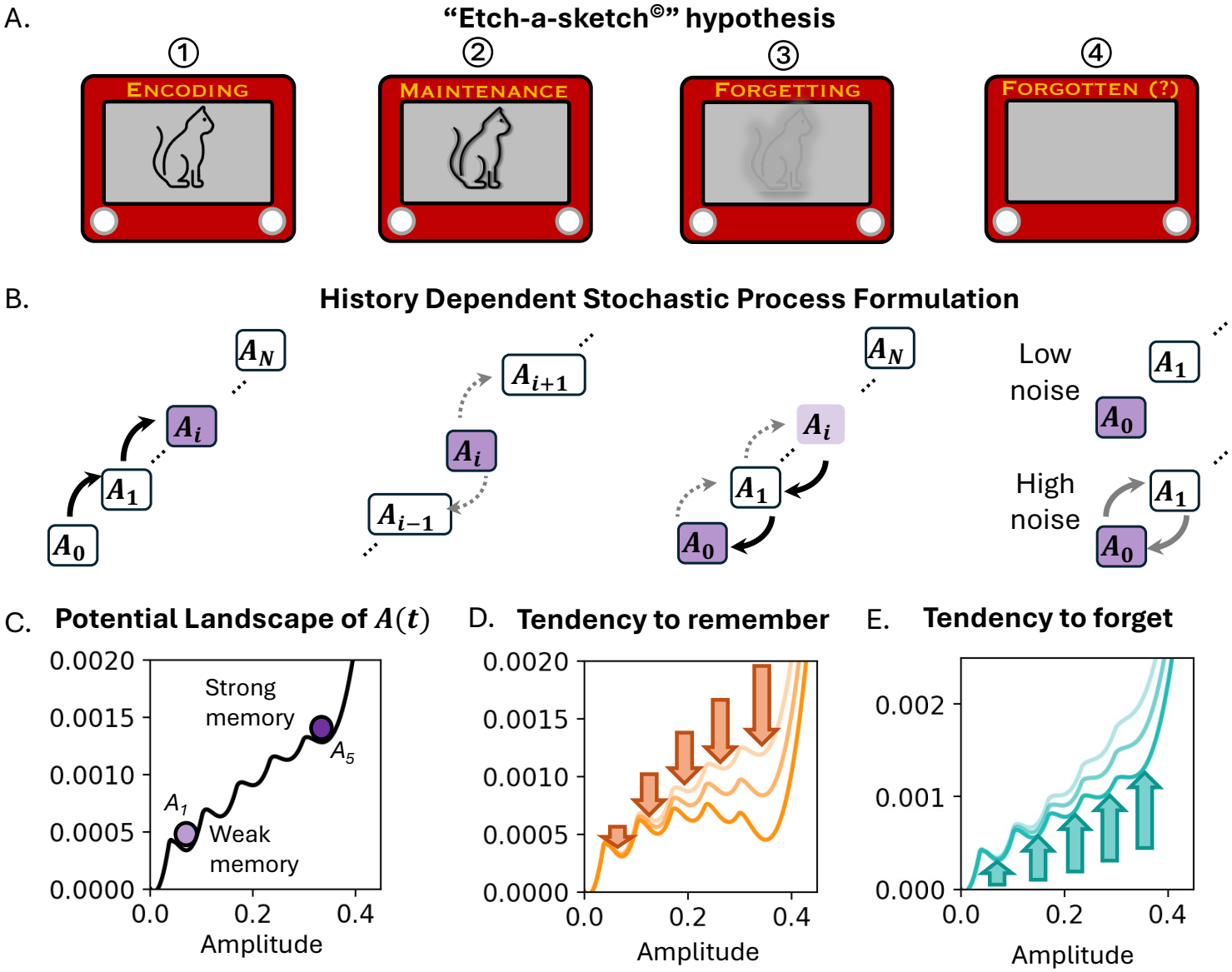
Amplitude dynamics as motion in a deforming energy landscape. **A**. The etch-a-sketch picture of passive clearance. We picture a delayed estimation memory as a drawing on an etch-a-sketch. The stimulus makes the drawing, it stays while the slate is still, and a rise in fluctuations once the task no longer demands attention shakes the slate clear. **B**. The amplitude as a jump process over discrete states. Encoding drives the state upward, and transitions are unlikely during maintenance, when noise is low and facilitation deepens the higher wells. Elevated intertrial noise and a tilting of the amplitude potential by removal drive decay toward the baseline state *A*_0_ = 0. Sufficiently large noise can ignite a bump from rest, which we call illusory activity. **C**. The energy landscape obtained from the amplitude equation, with stable states in the wells and unstable separatrices at the barriers between them. **D**. Facilitation, at low, medium, and high levels, increasingly stablizes the potential wells encoding memory states. **E**. Removal raises the potential landscape and reduces well barriers, easing the decay of the amplitude and encoded memory.

An effective energy landscape established by the graded population firing states governs the stochastic motion of the bump phase and amplitude, organized along the angle and radius of the polar plane (***Figure 3***C). Phase wanders with a diffusion coeffient that decreases with amplitude, so stronger bumps are more reliable. Amplitude hops between concentric wells in the landscape, each groove a stable amplitude whose ridge boundaries set how readily the amplitude hops. A memory is then a stochastically driven particle on this surface, holding the remembered angle in its phase and a degree of confidence in its radius. The surface is not fixed but reshaped by the synaptic variables as activity drives them. Facilitation deepens the wells, so a memory carrying a strong silent trace is harder to dislodge (***Figure 3***D), while removal raises the landscape and flattens the barriers, with strong enough removal erasing the outer grooves altogether (***Figure 3***E). The amplitude thus descends a surface being reshaped beneath it. Vesicle replenishment and depletion sets the depth of the wells while their depth sets how long the memory survives. Tracking escape rates over the moving landscape reduces the dynamics to hopping between the discrete states, derived in Materials and Methods.

### Optimal intertrial noise for clearing a memory

The reduced model gives a tractable, mechanistic way to ask what level of intertrial fluctuations best balances the stability and flexibility of working memory. Weak noise can leave a bump in place when the next stimulus arrives, producing serial bias. Strong noise facilitates the ablation of prior memories but can also ignite spurious memories before the next stimulus, creating distractors akin to the random-guessing component of mixture models (***Zhang and Luck, 2008; Bays et al., 2009***). Because a trace that has decayed to baseline is no longer decodable (***Lewis-Peacock et al., 2018; Tsubomi et al., 2024***), we identify forgetting with the amplitude reaching baseline, treat that state as absorbing when estimating mean times to forget, and characterize clearance by the mean first passage time for the amplitude to reach baseline along with the probability this occurs before the next trial begins.

The reduced chain tracks the amplitude and synaptic trajectories across all four stages of a trial, and individual runs retain the stairlike descent it predicts, which averaging smooths away (***Figure 4***A). Intermediate noise clears a memory fastest and most reliably (***Figure 4***B,C), in about a second, consistent with the experimentally measured timescale over which items are removed from working memory (***Lewis-Peacock et al., 2018; Tsubomi et al., 2024***). The full state distribution reveals the origin of the optimum (***Figure 5***). At low noise, the amplitude stalls in intermediate states and the memory persists throughout the intertrial interval. Near the optimum, fluctuations are strong enough to drive the amplitude rapidly to baseline but not to reactivate it. At high noise, the bump repeatedly reignites after an initial extinction at a position unrelated to any presented stimulus, producing an illusory memory.

**Figure 4.**
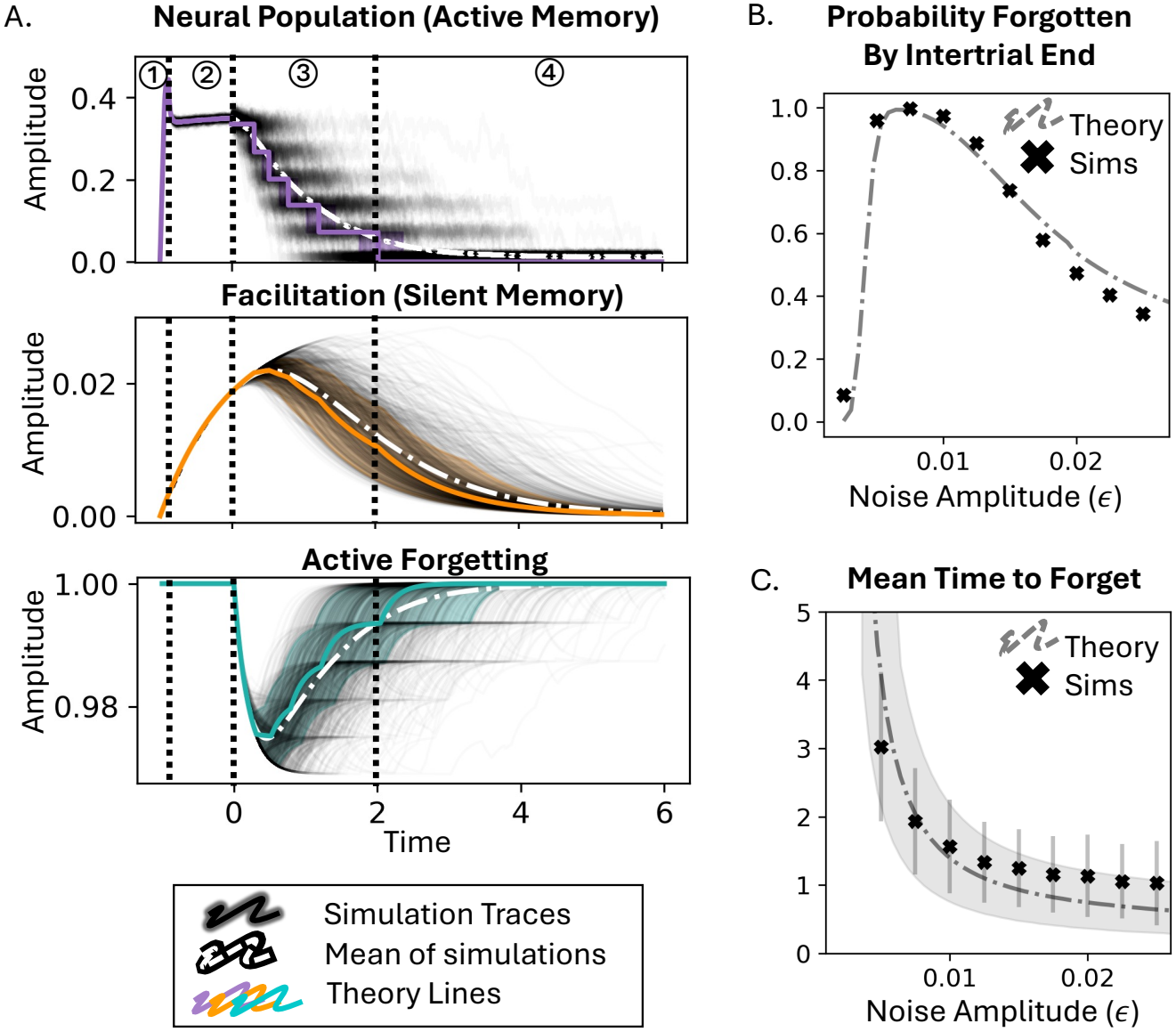
An intermediate intertrial noise level clears memories fastest and most reliably. **A**. Activity amplitude, facilitation, and removal across the four stages of a trial (1. encoding, 2. maintenance, 3. forgetting, 4. forgotten). Light grey traces are 1000 simulations, the white dotted line is their mean, and the solid colored lines are the theory, with shaded bounds marking the lower and upper quartiles of the predicted amplitude distribution (Materials and Methods). **B**. Proportion of trials in which the memory reached *A*_0_ by the end of a 6 s intertrial interval, as a function of noise amplitude, for theory (dash-dotted) and simulations (crosses). **C**. Mean time to first reach *A*_0_, as a function of the noise amplitude, from the chain with *A*_0_ absorbing, shown for the mean and the lower and upper bounds from A (dash-dot and shading). Simulations (crosses) record the time at which activity first falls below *θ*_1_, with error bars spanning one standard deviation.

**Figure 5.**
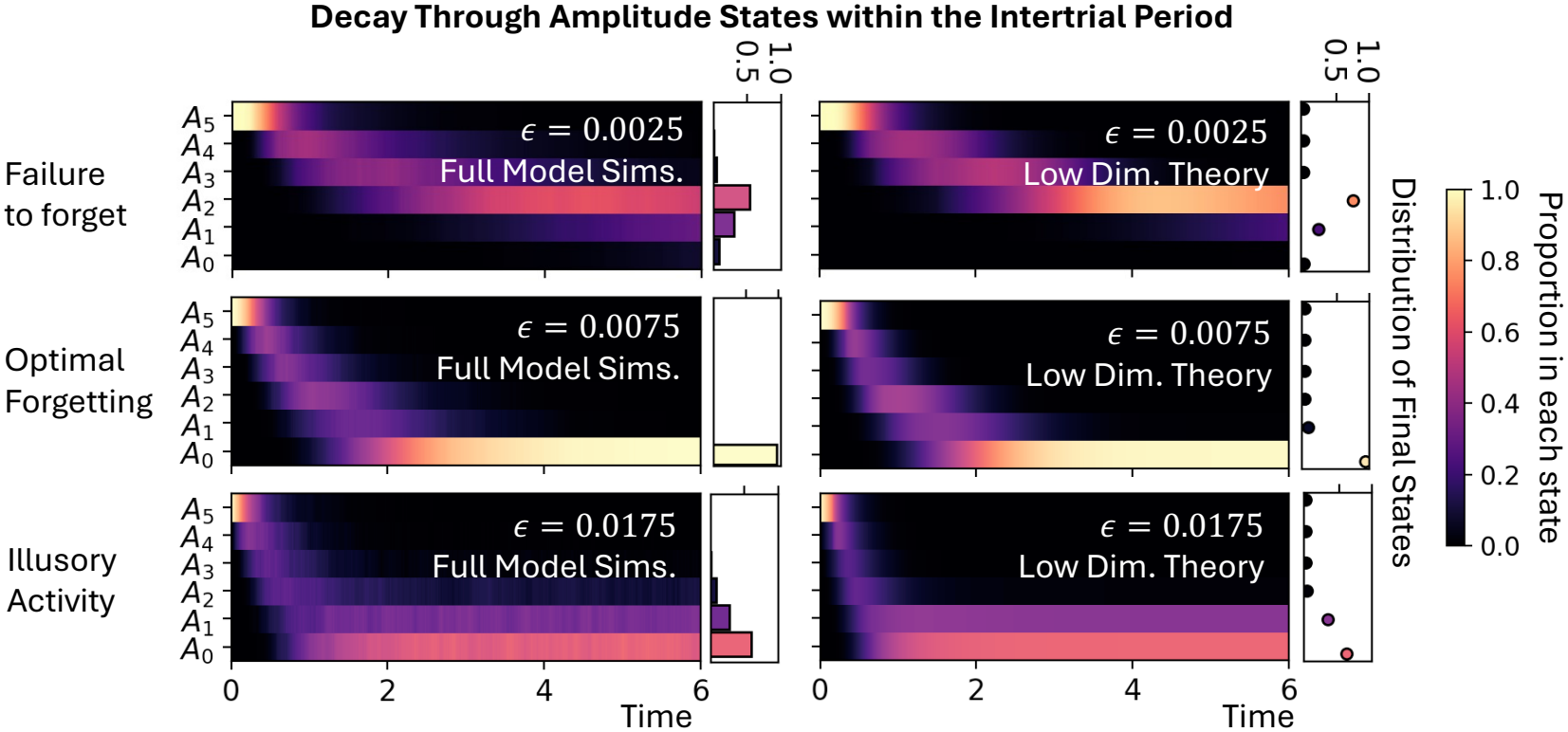
Failure to forget, optimal clearance, and illusory activity. Color indicates the proportion (simulations) or probability (theory) of the amplitude occupying each state at each point in the intertrial interval, with the distribution initialized in the highest amplitude state. Final distributions are shown to the right of each panel. Left column, full model simulations; right column, the low-dimensional theory. Rows show the outcome at the end of the interval for low, optimal and high intertrial noise.

### Overwriting established memories

We next asked what happens when a new stimulus arrives before an earlier memory has been cleared. In simulations of such overwriting, previously established neural traces bias a newly forming memory, producing systematic deviations that are attractive near the center of the new memory’s tuning and repulsive at its periphery (***Figure 6***A). To quantify this, we fix a brief incoming cue that would alone instantiate a high amplitude bump and vary the strength of the memory it must overwrite (***Figure 6***B). Weak prior memories are readily erased and generate little bias, while stronger priors resist being overwritten and more strongly shift the position of the new memory. To study the worst case scenario, we next fix the prior at the highest amplitude and vary how long the incoming cue is allowed to establish itself before the memory is read out (***Figure 6***C). Longer cue durations progressively suppress even this strongest bias, since a cue shown long enough to establish persistent activity at its position leaves little trace of the earlier memory, while brief cues leave it largely intact.

**Figure 6.**
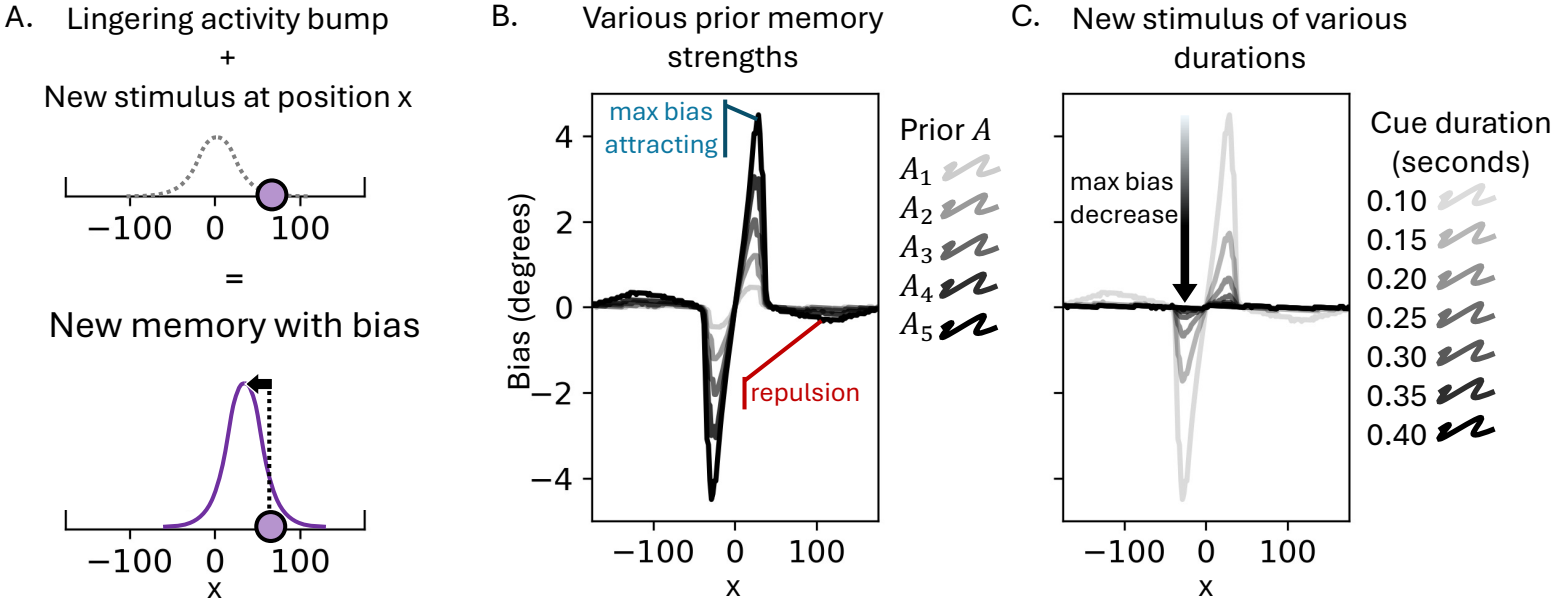
Strong prior memories resist overwriting and bias new ones. **A**. Overwriting schematic and how we measure biases. **B**. A 0.1 s cue results in a strong (*A*_5_) memory state. Biases are shown for overwriting memories of the prior amplitude strengths listed. Weak memories are easily overwritten and leave little bias. **C**. A strong (*A*_5_) prior memory state is overwritten by cues of increasing duration. Cues allowed to establish for a longer overwrite the prior memory more fully and reduce bias.

Overwriting-driven interference between successive memories has been proposed as a source of behavioral bias (***Kiyonaga et al., 2017***), but serial biases persist even after the neural signature of the earlier memory becomes undetectable, whether activity has dissipated or been actively suppressed (***Barbosa et al., 2020***). Our model shows why an activity-based account cannot, on its own, explain serial bias. Without a separate mechanism acting on the prior trace, a weak cue fails to displace a stronger memory (***Figure 6***B), so a well-encoded preceding trial would block encoding of the next. Cognitive control signals act on maintained representations during working memory tasks (***Kim et al., 2020***), and a suppressive signal of this kind restores flexible overwriting. We therefore treat the neural trace as suppressed in what follows and study the bias that remains, generated by slow but transient changes in synaptic resources left over from the previous memory, which we call synaptic ghosts.

### Serial dependence and memory ghosts

Serial dependence is the imprint one trial leaves on the next, measured as the deflection of a report toward or away from the previous stimulus as a function of the distance between them. In our account that imprint is generated by the synaptic ghosts of the previous memory: the facilitation and removal profiles still present after the intertrial interval, on top of which the incoming cue must form its representation. Because the reduced model predicts those profiles directly, we can run full trial sequences rather than isolated intervals, initialize each trial with the ghosts the last one left, and read the bias off the resulting response. The strength and timescale of each synaptic variable shape the ghost, so we can vary them one at a time and measure their effect on the bias.

Throughout we assume the most recent trial dominates the bias imposed on the next, since facilitation decays over seconds and earlier trials contribute relatively little (***Kilpatrick, 2018***). The theory predicts the synaptic ghosts left behind at the end of the intertrial interval, and a new cue presented against those ghosts settles into a bump whose offset from the cue location is the bias (***Figure 6***A). Sweeping the position of the previous target relative to the cue traces the bias curve, which we compare against full model simulations run with noise low during the trial and elevated during the intertrial (Materials and Methods). Previous targets clockwise of the present one are counted as positive, as are reports clockwise of the true target, so attraction appears as a positive slope through the origin and repulsion as a negative one.

Two model features broaden the simulated bias curves relative to the deterministic prediction.

First, the theory assumes a single ghost from the previous trial, but the facilitation left by earlier trials has not fully decayed, and because those trials were cued at other locations, their remnant sits off-center from the current profile. The ghost the incoming cue meets is therefore a sum of traces, wider than the predicted one and displaced by an amount that varies trial to trial with the recent stimulus history. Second, stochastic wandering during the delay adds zero-mean scatter about the drift the ghost imposes. In most simulated experiments, bias from overwriting does not contribute, because the protocol suppresses the established memory and any reignited activity before the next strong cue overwrites any remaining neural activity trace, so the bias we measure is largely due to the synaptic ghosts alone. The exception is the contrast-order asymmetry, where a weak cue can be pulled slightly by the remaining activity ghost. The asymmetry persists in the bias curves with and without that ghost, so it is still set by the synaptic ghosts.

### Balancing retention and clearance

In our model, the sign of serial bias is decided before the next stimulus arrives, by the structure of the remaining ghost: facilitation draws the new memory toward the previous one, and removal pushes it away. Their relative decay decides which survives, so we adopted the oculomotor design of ***Pascucci et al. (2019)*** (***Figure 7***A) and varied the removal timescale *τ*_*r*_ alone, while keeping the stationary profiles of the synaptic resource variables *q* and *r* fixed (***Figure 7***B). When *τ*_*r*_ approaches the timescale of neural activity, removal decays with the bump and leaves no ghost, so facilitation dominates and the bias is attractive. As *τ*_*r*_ lengthens, removal outlasts the bump, and the bias flattens and then turns repulsive once removal overtakes facilitation. The sign therefore moves continuously through zero as the timescale is varied. How large the bias is at each cue position depends on the ghost’s shape, not its sign: the phase responds to the gradient of the residual profile, which vanishes at its center and far from it, so the largest deflections occur for cues landing on its steep flanks (***Figure 2***).

**Figure 7.**
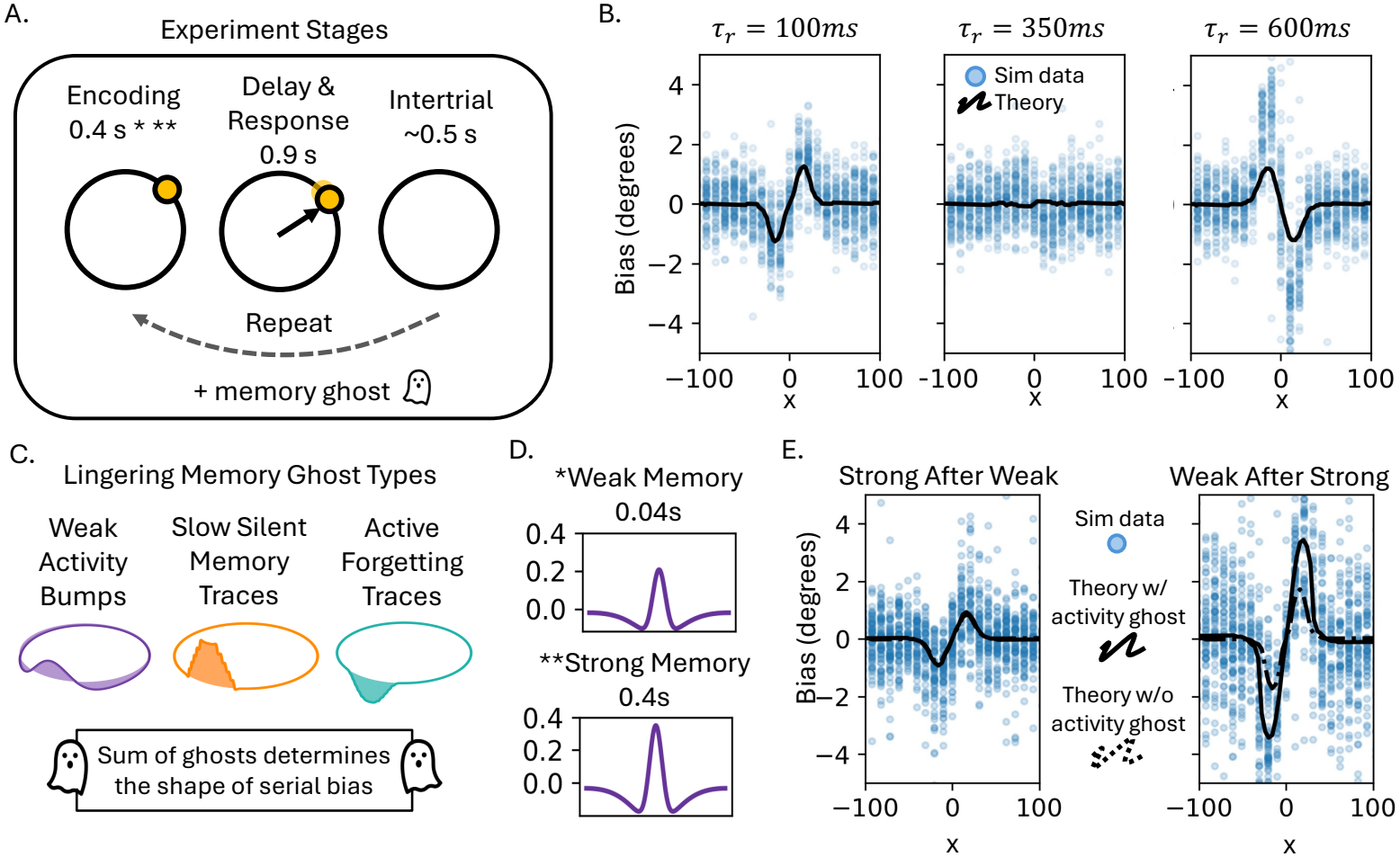
The balance of removal against facilitation sets the sign of serial bias. **A**. Modified oculomotor task following the design of ***Pascucci et al. (2019)***, common to both manipulations. An average of 0.5 s was used for the intertrial to compute the theory and run the simulations. The mask and blank fixation were considered together as the delay period of 0.9 s. **B**. Serial bias for three values of the removal timescale *τ*_*r*_ with *q*_0_ = 2 and *α* = 0.2. Lengthening *τ*_*r*_ shifts the intertrial ghost from facilitation- to removal-dominant, taking bias from attractive to balanced to repulsive. **C**. Three ghost types: facilitation, removal, and a weak residual activity bump. A ghost can be any mix of the three. With strong encoding, the weak activity bump has less impact than the synaptic types. **D**. The two orders of encoding strength: weak or strong. **E**. Serial bias for both orders of encoding strength, with strength set by cue duration in place of the contrast manipulation of ***Pascucci et al. (2019)***. Synaptic parameters were set with *q*_0_ = 3 and *α* = 0.1, assuming serial attraction as a baseline so we can examine largely how contrast impacts bias magnitude. A weak prior accrues little facilitation and imposes little bias on a strong stimulus that follows, while a strong prior imposes substantially more on a weak one even without a weak activity ghost. Points, full model simulations (140 trials in sequence, for 10 sessions with the distance from one cue to the next randomly selected from −100 to 100 in 10 degree increments); solid lines, theory with the sum of all three ghost types; dashed lines, theory ignoring a weak activity bump, which isolates the impact of the synaptic types. Positive offsets and errors are clockwise, so attraction appears as a positive slope through the origin.

***Pascucci et al. (2019)*** further found the bias to be asymmetric in contrast order. A low-contrast stimulus following a high-contrast one showed strong attraction, while the reverse order showed none, and the two same-contrast conditions did not differ from each other. Encoding strength in our model is set by cue duration, which stands in for contrast, and it reproduces this asymmetry (***Figure 7***D,E). A strongly encoded prior accrues more facilitation and leaves a ghost that deflects a weak stimulus substantially, while a weak prior leaves a ghost that clears readily and barely moves a strong one. When prior and current memories are equally strong, the two effects offset, since a strong prior imposes more bias but a strongly encoded current memory also resists it. The asymmetry follows from encoding strength alone, since the same amplitude state that sets a memory’s own precision also sets the size of the trace it leaves for the next trial. No separate reset of the prior trace by strong sensory input is needed.

### Reach and strength of removal span a space of bias curves

Removal is driven by activity, but there is no reason its spatial reach must match the activity that triggered it. Behaviorally, removal is not a single stereotyped process. Distinct removal operations act differently on a maintained representation (***Lewis-Peacock et al., 2018; Kim et al., 2020***), which leaves open how broadly across a tuned population any one of them acts. Candidate substrates differ on this point, since diffusive redistribution of a depleted resource pool would spread removal beyond the active synapses (***Palmer et al., 2026***) while locally triggered depletion would not, and we do not attempt to differentiate them here. Instead we treat the reach as a free parameter, scaling the spatial extent of removal relative to the bump by a factor *c*, with *c* > 1 for removal spread more broadly than the bump and *c* < 1 for removal confined more tightly to it (***Figure 8***A). The same gradient dependence that places bias at the ghost edges also determines whether removal can bias the bump at all. Only the part of a profile that is asymmetric about the bump can move it, so a spatially uniform change to *q* or *r* cannot move the bump, and broadening a profile weakens its bias. Strength and reach therefore act separately. When the two strengths are balanced, reach alone determines whether the bias survives. Little to no bias appears where removal and the bump have matching reach (*c* = 1, the white region in ***Figure 8***), and stronger attractive and repulsive biases appear as reach and strength vary, with the ‘dominant’ max bias and type determined by the location and magnitude of the absolute maximum of the bias curve.

**Figure 8.**
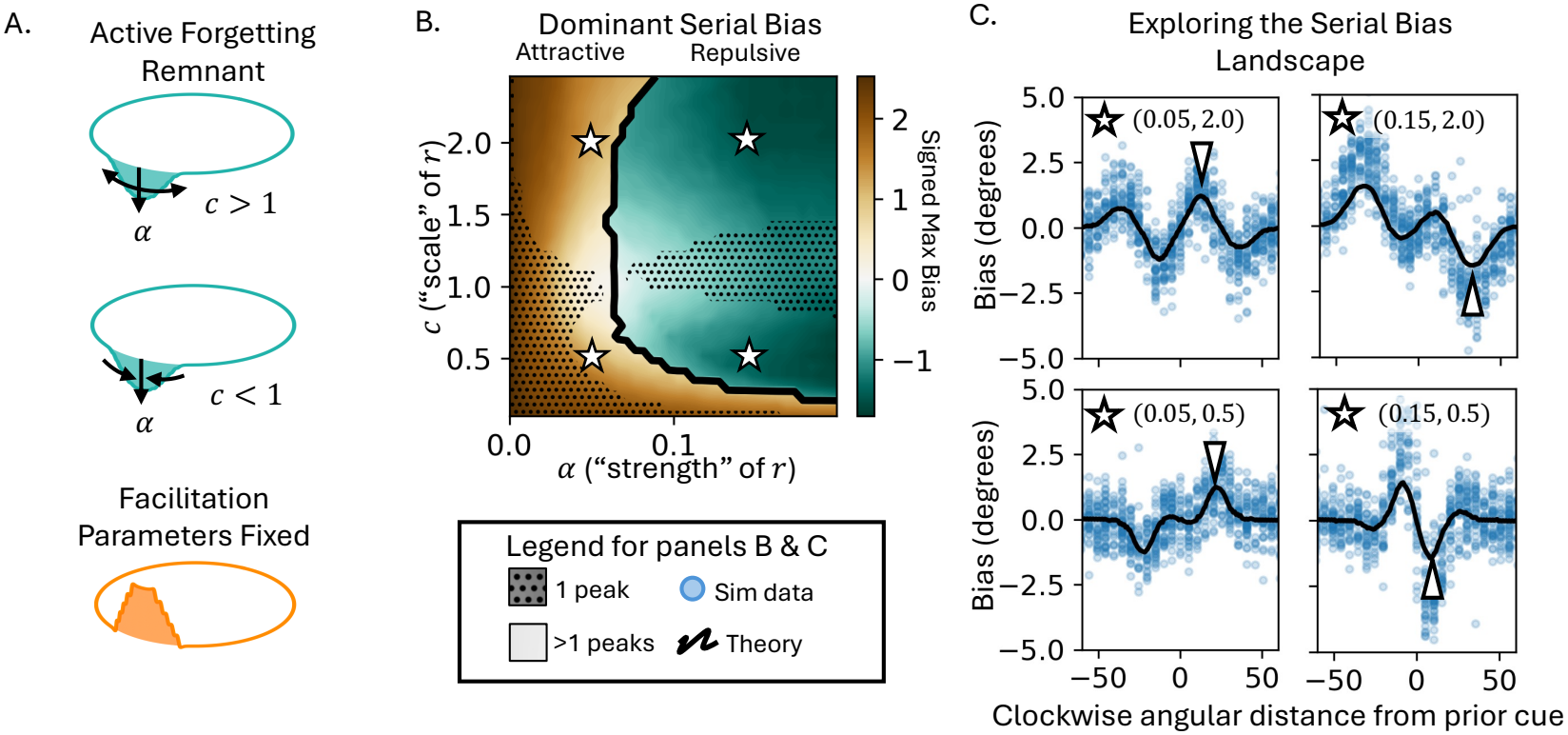
Varying reach and strength of removal produces an explorable space of bias curves. **A**. The facilitation ghost is kept constant with *q*_0_ = 2, *τ*_*q*_ = 1s. Timescales of active forgetting are set to *τ*_*r*_ = 600ms. The strength of removal *α* and scale (“reach”) of removal *c* are varied (larger *c* indicates further reach). **B**. The heatmap identifies the magnitude of the peak serial bias, with signs indicating if the dominant bias is repulsive (located in the left-half plane) or attractive (located in the right half-plane). The halftone region denotes where only a single peak was detected (using scipy.signal.find_peaks with a prominence of 0.001) which is where DoG-like curves would be found. **C**. Four sample parameter coordinates identified with stars were chosen to show mixed modes of serial bias in relation to full model simulations set up aligned with ***Figure 7***A with a strong stimulus. Points are full model simulations and solid lines are theory with the sum of all three ghost types.

Across the plane of removal strength *α* and reach *c*, the model produces serial bias curves resembling those used to describe behavior: the derivative of Gaussian (DoG) curves of ***Bliss et al. (2017***) and ***Pascucci et al. (2019)***, the Clifford model of ***Bliss et al. (2017***), which captures peripheral repulsive bumps, and the difference-of-DoG curves in recent work (***Pascucci et al., 2023***), along with multimodal curves (***Figure 8***C). The plane therefore provides a tunable space of synaptic mechanisms that can be fit to experimental data, linking the shape of a subject’s serial bias curve to the physiological implementation of their memory encoding and removal.

### The model fits pooled serial bias data

We next test whether this space of bias curves captures behavioral serial bias. With the bias curve space quantified in ***Figure 8***, we sweep the *α*-*c* plane to find the best fit to the bias levels in experiments 1 and 3 of ***Pascucci et al. (2019)***. We process the data as in their methods, taking a running average and jackknife standard deviation over overlapping windows of orientation differences, and fit derivative of Gaussian (DoG) curves to the result. We then apply our theory using the average timings and stages of each experiment, and compare the resulting bias curves with the data and with the DoG fits. We score each parameter pair by the root mean squared error and by *R*^2^. Both measures select the same parameters across the sweep, so we report *R*^2^.

Our neural field curves fit the data as well or better than the original DoG fits (***Figure 9***), and in some cases capture the slight repulsive bias at the flanks better, as in experiments 1 and 3 (***Figure 9***B and C, left). The fits also suggest mechanisms for the two task contexts of experiment 3, where subjects were instructed at random to respond or not. After a response, the bias is attractive overall (***Figure 9***C, left), suggesting that the silent memory dominates the ghost. After an instruction not to respond, the bias is more repulsive and the best-fit removal strength is larger (***Figure 9***A,C, right), consistent with clearance removing information marked as irrelevant. This remains a hypothesis, but individual strategies for encoding and clearing could explain the variable and seemingly contradictory biases reported across experiments (***Pascucci et al., 2023***).

**Figure 9.**
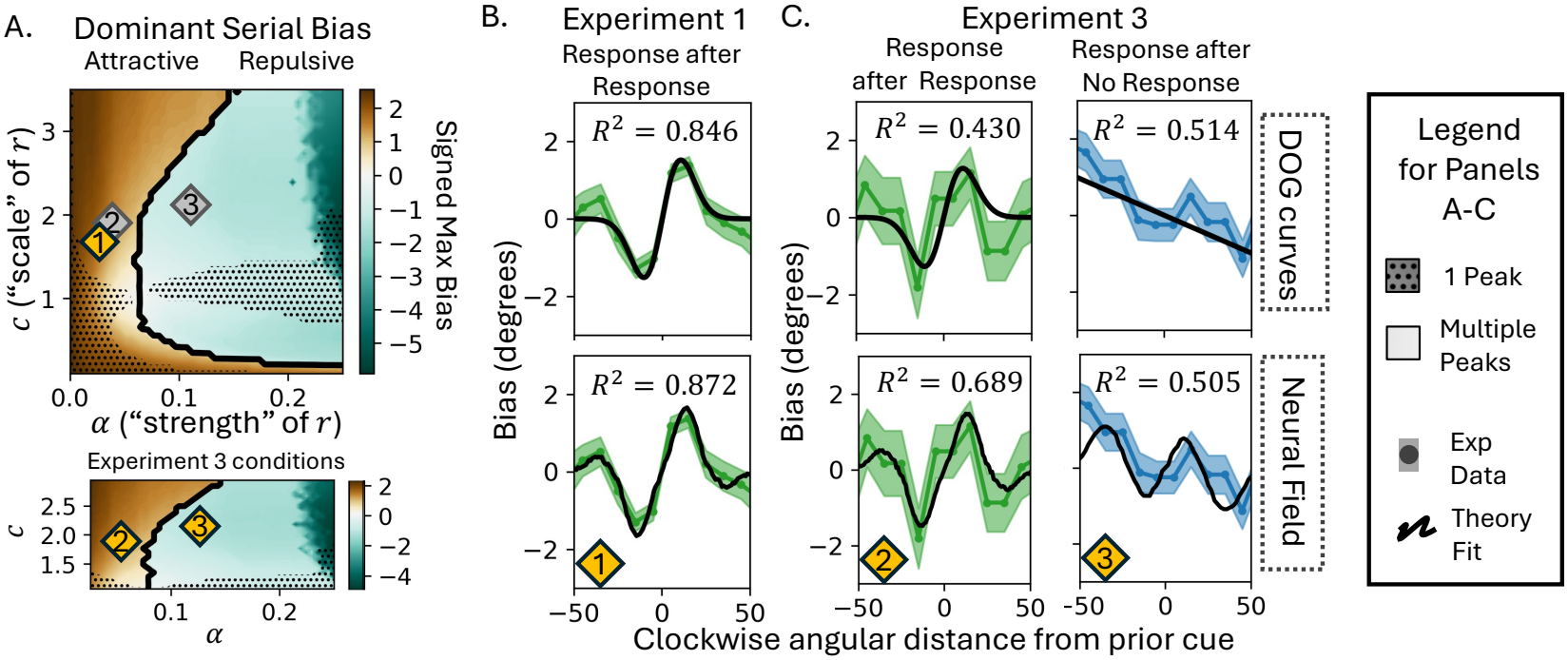
Neural field model fits to pooled serial bias curves. **A**. Heatmap of peak serial bias over a wider sweep than in ***Figure 8***B, with the best-fit parameters for experiments 1 and 3 labeled. Experiment 1 was simulated using the same schematic as in ***Figure 7***A. Experiment 3 had a longer masking period in the delay ***Pascucci et al. (2019***), which we also replicated (see Materials and Methods). **B**. Experiment 1 of ***Pascucci et al. (2019***). The top row shows the processed data with the DoG fit and its *R*^2^ value, and the bottom row shows the best neural field fit, selected by the lowest root mean squared error and the highest *R*^2^ value. **C**. Experiment 3 with the same layout as B, for responses after response trials (left) and after no-response trials (right). Our DoG fit to the no-response trials is wide and appears as a straight line and differs from the one reported by ***Pascucci et al. (2019***). Other parameters are as in ***Figure 8***.

### The model fits individual serial bias curves

Serial bias varies widely across individuals (***Bliss et al., 2017***), so we also fit the individual subjects of experiment 1 of ***Pascucci et al. (2019***) (***Figure 10***). Most subjects are fit well by the parameter slice and weight kernel used for the pooled data (***Figure 10***B). Of these, half have best fits in the repulsive region of the heatmap, which suggests stronger removal of the previous memory at fixed facilitation, and half in the attractive region, which suggests weaker clearance in this task (***Figure 10***A). One subject in particular is not fit well within the slice (***Figure 10***C). Subject 4 shows an attractive bias much stronger and wider than in the pooled curves. Such outliers are expected, since individuals may use different strategies and mechanisms for the same task, and adjusting parameters beyond the slice captures subject 4. Widening the weight kernel and raising the firing thresholds while maintaining the same set of metastable states, together with rescaling the intertrial noise and facilitation strength, yields a bias curve that fits this subject (***Figure 10***D). Thus the model links neural mechanisms to behavior across tasks and individuals, and it suggests that the balance of encoding and removal depends on the task context.

**Figure 10.**
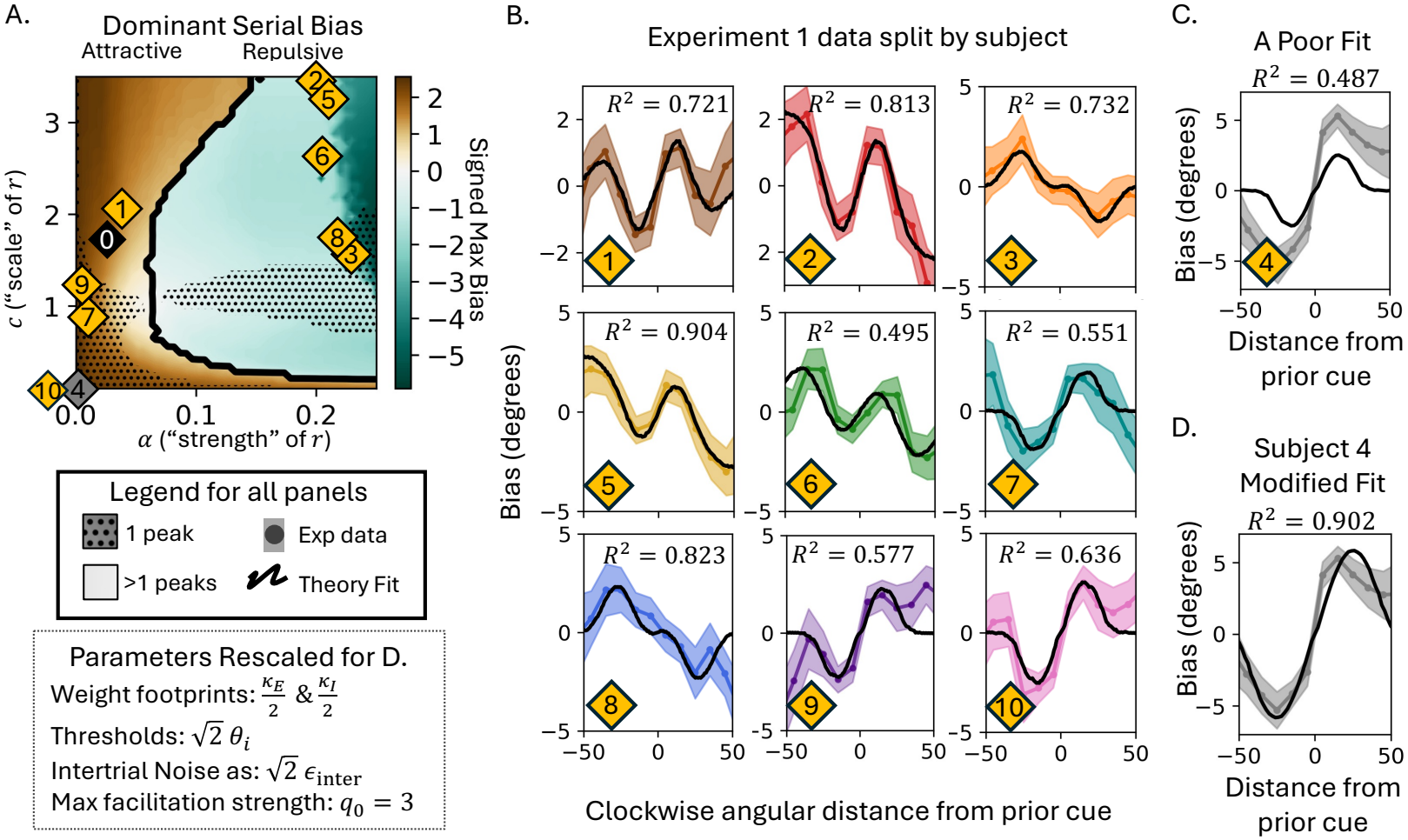
Neural field fits to individual serial bias curves. **A**. Heatmap of peak serial bias with best-fit parameters labeled by subject. Subjects 2, 5, 6, and 8 lie in the repulsive region, and 1, 7, 9, and 10 lie in the attractive region. The black diamond (0) marks the pooled fit in ***Figure 9***B (bottom), and the gray diamonds (3 and 4) mark fits judged unsatisfactory. Subject 10 is offset from 4, which has the same best-fit coordinates. **B**. Individual data with running averages (colored lines, shaded envelopes) and the neural field fit (black lines), with *R*^2^ above each panel. **C**. Subject 4 has a stronger, wider attractive bias than the pooled data, yielding an unsatisfactory fit for the facilitation parameters chosen here. **D**. Improved fit for subject 4 with wider weight footprints (halved von Mises concentrations), rescaled thresholds and intertrial noise, and stronger facilitation (values below the legend). Other parameters are as in ***Figure 9***.

## Discussion

We have developed a neural circuit model in which the memory of a trial is carried jointly by a decaying bump of persistent activity and a slower, activity-silent synaptic trace, and in which that trace is removed by two separable mechanisms. Passive clearance degrades the trace through accumulated fluctuations once attention is withdrawn, while active clearance begins once task demands wane and accelerates the depletion of presynaptic resources. Reducing the model to coupled equations for bump amplitude and phase, and treating the amplitude as a time-inhomogeneous chain over discrete memory states, yields predictions for the time to forget, the probability that a memory has been cleared by the end of the intertrial interval, and the bias imparted to the following trial, which we fit to behavioral data (***Pascucci et al., 2019***). This approach allows for greater interpretability since a single run of the reduced model replaces many simulations of the full system.

Clearance is non-monotonic in intertrial noise, and the sign of serial bias is set by the relative timescale of removal and facilitation. With too little noise the trace fails to decay within the interval, and with too much subthreshold fluctuations reignite activity into what we have termed illusory memory, so there is an intermediate noise amplitude at which forgetting is both fast and reliable (***Figure 4, Figure 5***). For serial bias, when removal decays quickly alongside the neural signature, facilitation dominates the intertrial ghost and bias is attractive. As the removal timescale lengthens, removal first balances and then dominates the synaptic residue, and bias becomes repulsive (***Figure 7***B). Attraction and repulsion are therefore not signatures of distinct circuits but of one circuit operating at different points along a single trade-off between retention and clearance.

Our modeling framework provides a mechanistic account of bias sign in delayed estimation tasks. In the reactivation framework of ***Barbosa et al. (2020***), repulsion arises when a reactivated bump interacts with the current memory through lateral inhibition, so the sign follows from the geometry of two active representations and is tied to the distance between successive stimuli, attractive when they are near and repulsive when they are far apart. In our model the sign is set before the new stimulus arrives, by which of the two synaptic ghosts survives the intertrial interval, and it moves continuously through zero without any change to the connectivity. Thus, the two accounts predict different bias curves. Reactivation requires attraction and repulsion to coexist within one curve at different distances, while removal timing predicts that the whole curve can change sign, so a condition showing repulsion at near distances need not show attraction anywhere.

***Pascucci et al. (2019***), whose contrast manipulation we reproduce above, reach the opposite conclusion about where the two signs come from, attributing attraction to the persistence of read-out weights in a decision stage (decisional inertia) and repulsion to low-level sensory adaptation, at separate stages of a hierarchy. Their Experiment 3 is the sharpest version of the claim, since withholding the response abolished attraction and left repulsion. In our model, a withheld response marks the memory as no longer needed, so active clearance begins at once and depletes the synaptic residue, which shifts the bias toward repulsion. Recovering their contrast-order asymmetry from the intertrial ghost alone, without a decisional stage, suggests that the hierarchy is not required for the pattern, though it does not rule out a decisional contribution. Our model has no motor response or decision stage, and the withheld-response result is captured only through its effect on clearance, so how a decisional process would interact with the ghost remains untested here.

We take as our starting point that bias sign is under task control within a fixed circuit and a fixed stimulus distribution. Actively removing an item from working memory converts attraction into repulsion (***Shan and Postle, 2022***), a memory-based decision about the previous item flips the direction of bias (***Chen and Bae, 2024***), and top-down control modulates the interaction between memory and perception trial by trial (***Teng et al., 2022***). Normative accounts such as that of ***Fritsche et al. (2020***), which obtains both signs from an efficient observer combining a prior over recent stimuli with adaptation, and its extension to a full hierarchy of priors of differing precision (***Ufer and Blank, 2026***), and network accounts such as ***Boboeva et al. (2024)***, which unifies recency and central-tendency biases within a single architecture, explain why both signs occur across conditions but not why the sign is controllable this way. A clearance mechanism that begins when task demands wane, rather than a fixed property of the connectivity, provides that substrate.

The same framing may be informative about disorders in which serial dependence is altered. ***Stein et al. (2020)*** report markedly reduced serial dependence with preserved memory precision in anti-NMDAR encephalitis and schizophrenia, and a quantitative comparison between data and simulations favors a deficit in NMDAR-dependent short-term potentiation over a change in cortical excitation. Our model makes this dissociation explicit, since within-trial precision is governed by bump diffusion at fixed amplitude while serial bias is governed by the residual synaptic profiles at the end of the intertrial interval. Weakening facilitation shrinks the ghost that biases the next trial while leaving the amplitude states, and hence the precision of a single memory, intact. We add that the same reduction in serial dependence could arise from removal that is too strong or too slow to decay, in place of facilitation that is too weak, and that the two routes differ in whether bias is merely reduced or driven past zero into repulsion.

Several predictions from our model are testable in existing paradigms. Any manipulation that changes how quickly removal decays relative to facilitation should move serial bias continuously from attractive through balanced to repulsive, rather than switching it between two discrete regimes, so intermediate conditions should show a flattened bias curve rather than a mixture of attractive and repulsive trials. Because clearance is non-monotonic in intertrial noise, bias should also be non-monotonic in the duration of the intertrial interval, with the weakest bias at the interval that clears the trace most reliably and a partial return of bias at longer intervals if fluctuations reignite subthreshold activity. An explicit cue to forget the memory should strengthen removal and push the bias toward repulsion, as the withheld-response condition of ***Pascucci et al. (2019***) suggests (***Figure 9***C). Because *γ* ties removal to task engagement, manipulations of attention or engagement during the interval should change the strength of removal, and hence the sign of bias. One consequence of the same logic has already been observed. Stronger memories both accrue more facilitation and deplete resources faster, so a strongly encoded stimulus imposes a larger bias on a weak stimulus that follows than the converse (***Figure 7***D,E), as in the contrast-order asymmetry reported by ***Pascucci et al***. (***2019***).

As noted, our model does not include motor responses. A response can reignite or elevate activity and reinforce the neural trace of the remembered location, and the previous trial’s report predicts the following trial’s bias as well as the previous stimulus does (***Papadimitriou et al., 2015; Bliss et al., 2017***). Within our framework this acts as a brief input at the end of the trial that re-elevates the amplitude state and re-centers the facilitation profile on the reported location. ***Papadimitriou et al. (2015***) makes the point concrete by presenting the target again after the response and rewarding a corrective saccade, so reinforcement and motor reactivation are two instances of one mechanism. Including both reinforcement and motor reactivation would allow our model to address why bias tracks the report.

Plasticity in our model acts on a single, fast timescale. Both synaptic variables are driven by instantaneous activity, so *Q*_*i*_ and *R*_*i*_ vary monotonically with *A*_*i*_ (***Figure 2***B,C) and facilitation uniformly deepens the wells of the landscape while removal uniformly raises them (***Figure 3***D,E). Empirical work points the other way. Under the non-monotonic plasticity hypothesis (***Ritvo et al., 2019; Newman and Norman, 2010***), the change in a memory depends on its activation in a U-shaped way, so that weak activation leaves it unchanged, moderate activation weakens it, and strong activation strengthens it. Moderate activation of items held in working memory is followed by worse memory for them (***Lewis-Peacock and Norman, 2014***), which has been attributed to slower presynaptic processes such as post-tetanic potentiation that engage only above a high level of activity (***Zucker and Regehr, 2002; Fioravante and Regehr, 2011; Vandael et al., 2020***). Our formulation therefore has no amplitude range in which a memory is maximally fragile, and intermediate states are never more likely to be cleared than the state above them. Capturing this would require a second, slower potentiation variable recruited only above a higher activation threshold, which would enter the reduced description as *q* does, since the transition rates are defined per amplitude state.

Our analysis focuses on short trial and timescale histories. We take the intertrial ghost to provide information from the preceding trial alone, which holds to leading order since facilitation decays over seconds (***Kilpatrick, 2018***), but serial dependence accumulates across several trials (***Barbosa and Compte, 2020***). Residual facilitation from earlier trials adds to the synaptic ghost profile, which we expect contributes to the spread around the predicted bias curves in ***Figure 7***B,C, and tracking a small number of such profiles would let the reduced description address the build-up itself. Memories also persist for hours, implicating mechanisms slower than any we include (***Davis and Zhong, 2017***). Slower processes such as microglial synaptic elimination (***Wang et al., 2020***) and glial regulation of transmitter recycling (***Araque et al., 1999; Vignoli et al., 2016***) could be substituted for *r* without changing the reduction, which depends on the removal variable only through its stationary profiles *R*_*i*_ and relaxation timescale *τ*_*r*_. A spatially extended treatment of astrocytic resource recycling in a neural field is developed in ***Palmer et al. (2026***).

Taken together, these results suggest that forgetting is a mechanism in its own right, with its own timescale and triggering conditions, and that bias on one trial reads out how thoroughly the previous trial was cleared. The apparent inconsistency of serial biases across tasks and populations may then reflect a trade-off managed differently across environmental demands.

## Materials and Methods

### Model equations

The full model is (1), a stochastic integro-differential equation for population activity coupled to two slower equations for the synaptic variables. Activity *u*(*x, t*) is defined on the periodic domain *x* ∈ [−*π, π*] and relaxes on the timescale of population firing, taken to be 10 ms, so a stimulus too weak to drive neurons above threshold decays without encoding while a sufficient one is sustained by recurrent feedback. This feedback is the convolution 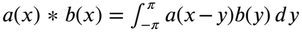 of the weight kernel with the synaptically modulated firing rate, constructed as in ***Cihak and Kilpatrick (2024b***). Angles are reported in degrees in the figures, following the behavioral literature, while analysis is carried out in radians, so mode *j* of the weight kernel has wavenumber *j*.

The weight kernel *w*(*x*) sets the recurrent connectivity. Neurons with similar stimulus preferences are more strongly connected, so connection strength peaks at *x* = *y* and decays with|*x* − *y*|. Excitatory and inhibitory populations are collapsed into a single effective connectivity *w*(*x* − *y*) = *w*_*E*_(*x* − *y*) − *w*_*I*_ (*x* − *y*), which a separation of timescales justifies (***Amari, 1977; Pinto and Ermentrout, 2001***), with each contribution a von Mises profile *w*_*k*_(*x*) = *A*_*k*_ exp [*κ*_*k*_ (cos(*x*) − 1)]. Truncating *w* to a finite set of even Fourier modes gives

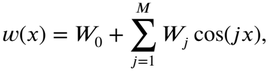

with the *j* = 1 mode dominant and positive, reflecting local excitation and lateral inhibition (***Goldman-Rakic, 1995; Compte et al., 2000; Wimmer et al., 2014***).

We take the firing rate to be a staircase with *N* steps,

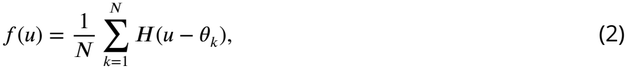

where *H*(*u* − *θ*) = 1 for *u* ≥ *θ* and 0 otherwise. Appropriate thresholds *θ* = [*θ*_1_, …, *θ*_*N*_] give *N* marginally stable bump solutions, so a stimulus centered anywhere on the ring can be encoded at any of *N* amplitudes (***Cihak and Kilpatrick, 2024b***), an amplitude discretization known to emerge in some parametric working memory systems (***Koulakov et al., 2002; Goldman et al., 2003***). Two synaptic variables modulate this rate. Short-term facilitation *q*(*x, t*) acts on the timescale of seconds (*τ*_*q*_ = 1000 ms) and follows a vesicle supply and depletion model of synaptic strengthening (***Tsodyks et al., 1998; Hennig, 2013***), strengthening synapses at rate *β* up to the available resource ceiling *q*_0_. The removal variable *r*(*x, t*) represents an internal presynaptic resource pool, such as readily releasable vesicle stores, and appears inside the feedback convolution because it modulates synaptic efficacy directly. Its recharge rate is time-varying, *γ*(*t*) = *γ*_*on*_I_[trial]_(*t*) + *γ*_*off*_ I_[intertrial]_(*t*) with *γ*_*on*_ *≫ γ*_*off*_, so restocking keeps the pool full during the trial and withdraws at its end, after which the depletion term *αrf* (*u*) drains it through residual firing until the bump collapses. Traces at higher amplitude have larger *f* (*u*) and so deplete faster (***Zucker and Regehr, 2002***). For tractability we take the rapid-refilling limit in the attended state, *γ*_*on*_ → ∞ with *γ*_*off*_ = 1, so *r* ≡ 1 through the trial and depletes only during the intertrial interval. Thus *γ* ties removal to task engagement, which is the sense in which active clearance begins once task demands wane. This limit also justifies the additive form *q*+*r* in (1), in place of the multiplicative combination of facilitation and depression in standard treatments (***Tsodyks et al., 1998; Mongillo et al., 2008***), since *r* is fixed during the trial, where efficacy is 1 +*q*, and relaxes on the faster timescale *τ*_*r*_ during the intertrial interval, which keeps the reduction linear in the synaptic variables. We take *τ*_*r*_ = *O*(100) ms (commonly *τ*_*r*_ = 200 ms unless otherwise noted), faster than facilitation, since removal must act within the intertrial interval, not over the seconds on which conventional depression recovers (***Figure 7***B varies this choice). We vary the spatial extent of removal relative to the bump by a factor *c*, replacing *f* (*u*(*x, t*)) with *f* (*u*(*x / c, t*)) in the depletion term of the *r* equation, truncating or zero-padding on the ring where needed.

Input cues are parameterized by the convolution

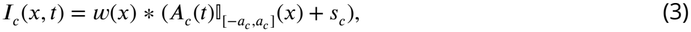

where 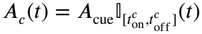 sets the temporal profile of the cue, I_Ω_ is the indicator of the set Ω, and *a*_*c*_ is the cue halfwidth. The offset *s*_*c*_ adds a uniform component that the kernel converts into a net inhibitory input, which aids in overwriting an established memory. A sufficiently weak cue can still fail to overwrite a stronger existing trace (Overwriting established memories).

Bump wandering and passive clearance both enter through the stochastic term. The spatially extended Wiener increments have zero mean and spatial correlations ⟨*dW* (*x, t*)*dW* (*y, s*) ⟩ = *C*(*x* −*y*)*δ*(*t* − *s*) *dt ds*, with *δ* the Dirac delta. The correlations are generated by convolving white noise increments *d*ϒ(*x, t*) with a filter *ℱ* (*x*), so that *dW* (*x, t*) = *ℱ* (*x*) * *d*ϒ(*x, t*) gives 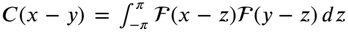 (***Kilpatrick and Ermentrout, 2013***). The noise strength *ϵ* is weak during the trial, *ϵ* = 0.001, which produces stochastic wandering of the bump, and elevated during the intertrial interval, *ϵ* = 0.0075 unless stated otherwise, which drives the bump amplitude down through the states.

#### Translating Experiments to Simulations and Other Numerical Details

Simulations of (1) use the Euler–Maruyama method with the time step in ***Table 1***, convolutions by FFT, and integrals by Riemann sum or trapezoidal rule as appropriate. The reduced chain is evolved with a multirate explicit Euler scheme (***Günther and Sandu, 2025***), because rebuilding the transition rate matrix at every step is expensive and the rates change only on the timescale of the synaptic variables. The amplitude distribution is advanced at *dt* = 0.1 ms, while the synaptic variables and the rate matrix are updated every 100 *dt*.

To mimic experiments done in the force adjustment visuo-spatial tasks by ***Pascucci et al. (2019)***, we examined their methods and translated them to the different stages incorporated within our model. We used the same cue presentation periods as in experiments 1 (0.4 s) and 3 (0.5 s). The masking and blank fixation before response we take together as the “delay” period in our model. We treat masking simply as part of the delay, which totals 900 ms for experiment 1 and 1.5 s for experiment 3. The duration of intertrial intervals was randomly chosen between 400ms and 600ms in experiment 1. For simplicity we took the average of 500ms as our intertrial period. The duration of intertrial intervals in catch trials for experiment 3 was noted in ***Pascucci et al. (2019)*** to be a running average of individual reaction times during the task. For our purposes we set this to also simply be a fixed 500ms period similar to experiment 1, which is also within the reasonable range of human reaction times. Fixing the intertrial interval lets us examine pooled data across the *α*-*c* plane; varying it would be a natural extension.

### Phase-amplitude reduction

We reduce (1) by exploiting the separation between the fast activity and the slower synaptic variables. We construct the stationary solutions, then the evolution of the facilitation and removal profiles, then the split of *u*(*x, t*) into phase Δ(*t*) and amplitude *A*(*t*), which together give the time-inhomogeneous chain used throughout.

Stationary solutions *q*(*x, t*) = *Q*(*x*) and *u*(*x, t*) = *U* (*x*) solve (1) with *ϵ* ≡ 0, *I*_*c*_ ≡ 0, and *r* ≡ 1 as in the switch limit above, satisfying

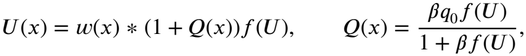

and hence

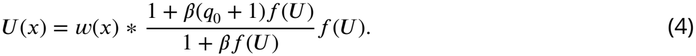

This gives six states, indexed 0 through 5, with state 0 the off state *U* (*x*) = 0. The first nontrivial solution is fixed by the threshold crossing *θ*_1_ = *U*(±*a*), which occurs at *f* (*U*) = 1/*N* and determines the halfwidth *a* and hence the state 1 profile and its amplitude *A*_1_. Higher states follow from the ansatz *U* (*x*) = *A*Ũ (*x*), where the shape Ũ (*x*) = *U* (*x*)/*U*(0) is preserved across states and only the amplitude changes (***Figure 2***A). Evaluating *U*(0) = *A* gives

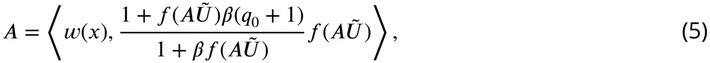

with 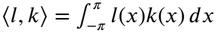.

We track two aspects of the activity profile, the phase Δ(*t*), which wanders over the delay and is biased by prior memories, and the amplitude *A*(*t*), which rises with encoding strength and decays with clearance. Following ***Cihak and Kilpatrick (2024b***), we partition the dynamics using the linearized system and its eigenfunctions (***Carroll et al., 2014; Kilpatrick and Ermentrout, 2013; Kilpatrick, 2018***), taking the ansatz that leading-order perturbations shift *A*(*t*) and Δ(*t*) while the shape Ũ is preserved,

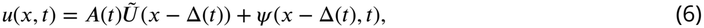

with ‖*ψ*‖ *≪* 1. Expanding to leading order,

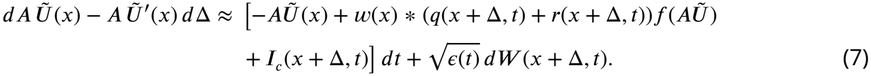

Because *q* evolves on the slow timescale it lags the activity, so its center of mass Δ_*q*_ need not coincide with Δ, and we expand *q*(*x* − Δ_*q*_ + Δ, *t*) ≈ *q*(*x, t*) + (Δ − Δ_*q*_)*∂*_*x*_*q*(*x, t*) + …. The removal variable responds faster, so Δ_*r*_ ≈ Δ and *r*(*x* + Δ, *t*) ≈ *r*(*x, t*). Integrating against the even and odd functions Ũ (*x*) and *f*′(*A*Ũ)Ũ′(*x*) then gives

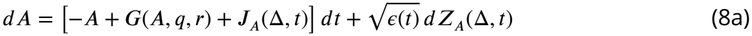

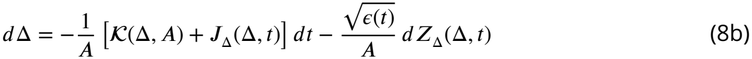

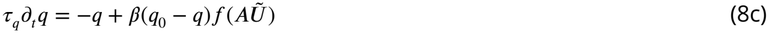

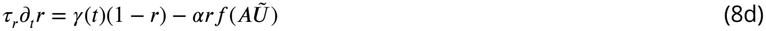

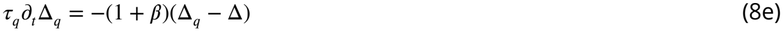

Where

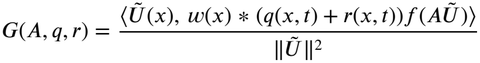

gives the effect of recurrent connectivity on the amplitude,

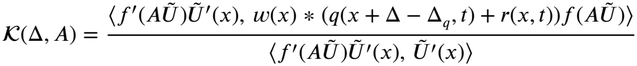

the drift arising from the lag of the facilitation profile behind the bump. The cue terms are the projections of *I*_*c*_(*x* + Δ, *t*) onto Ũ and *f*′(*A*Ũ)Ũ′,

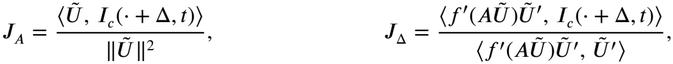

and *dZ*_*A*_ and *dZ*_Δ_ are the same projections of *dW* (⋅ + Δ, *t*).

For the decay of activity we follow the amplitude alone, deferring the phase to the treatment of overwriting and serial bias below. The amplitude behaves discretely, settling rapidly toward the nearest stationary solution, while the synaptic variables respond more slowly. As noted above, the stationary solutions comprise the trivial state *A*_0_ = 0, five nonzero stable states *A*_1_ through *A*_5_, and five unstable separatrices between them. Under small noise, and without inputs or plasticity, transitions are unlikely during the delay. Plasticity and removal change this, and the effect of each is most easily seen in the potential landscape of the amplitude equation.

Dropping inputs, the amplitude equation reads

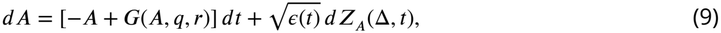

with associated Fokker-Planck equation

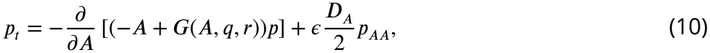

for the density *p*(*A, t*), where the noise has variance 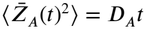 and diffusion coefficient

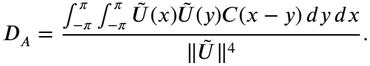

The potential landscape follows from −*V*′(*A*) = −*A*+*G*(*A, q, r*), and because *q* and *r* evolve slowly the landscape deforms with them. Stationary amplitude states sit in the valleys and unstable separatrices on the hills (***Figure 3***C). Facilitation both reduces bump wandering, as in ***Cihak and Kilpatrick (2024b***), and deepens the wells, making escape to a lower amplitude harder (***Figure 3***D). Removal raises the landscape instead, easing descent, and strong enough removal smooths the upper valleys away entirely (***Figure 3***E).

To predict times to forget we track the expected path of the amplitude through the states on a landscape that moves. Facilitation shifts it as a whole and evolves slowly over the intertrial interval according to the mean amplitude state, while removal acts on an intermediate timescale and equilibrates quickly to the profile of whichever state the amplitude currently occupies as that state itself decays toward *A*_0_.

### Synaptic variable evolution

Predicting the bias one trial imposes on the next requires the average profiles of *u, q* and *r* surviving to the end of the intertrial interval. Since both synaptic variables are slower than the activity, with facilitation the slowest of the three, we obtain these by separation of timescales, taking the activity to equilibrate rapidly to one of its stationary solutions and the amplitude to jump between states as described above.

Both synaptic variables then relax exponentially toward the stationary profile of whichever state the amplitude occupies. For facilitation these are

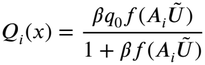

(***Figure 2***B), and for removal

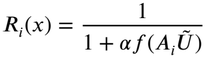

(***Figure 2***C). Because *τ*_*r*_ is short, *r* is quasi-stationary and its transitions between profiles appear nearly discrete.

Stochastic perturbations of the activity blur the piecewise edges of these noiseless profiles and affect the short-term dynamics (***Cihak and Kilpatrick, 2024a***), so we convolve *Q* and *R* with a Gaussian kernel *B*(*x, σ*). The widths are 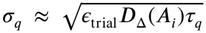 and 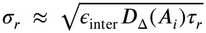, with *D*_Δ_(*A*_*i*_) the diffusion coefficient of the bump center at amplitude *A*_*i*_ in the absence of plasticity (***Cihak and Kilpatrick, 2024b***). Each width is the distance the bump wanders during the window over which the corresponding synaptic variable integrates. We assume both widths relax quickly following an amplitude transition.

### Intertrial ghost dynamics as a history-dependent time-inhomogeneous chain

We assume the noise and removal during the intertrial interval suffice to drive the amplitude to *A*_0_, although noise too large reignites activity into an illusory memory, and we compute the mean time to forget together and the probability that a memory has been cleared by the end of an interval *T*_*inter*_.

We use a continuous-time, time-inhomogeneous chain over the six amplitude states. Transition rates are the ratio of the escape probability from either end of a well to the mean time to transition out of it (***Cihak and Kilpatrick, 2024b***), both evaluated on a landscape that deforms as the synaptic variables evolve. A single run of the chain gives the full amplitude distribution 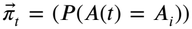 for *i* = 0, …, 5, the expected evolution of facilitation and removal, the time to reach state 0, and the probability of having reached it at any point in the interval, all of which would otherwise require many full-model realizations. The landscape and rates track the expected amplitude state, whose index we write 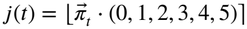.

Mean escape times follow from recasting (10) as a first passage problem, taking *A*(*t*) to equilibrate rapidly to the nearest stationary solution, so that escape is measured from the valley *j*(0) starting at *A*_*j*(0)_. At the start of the interval 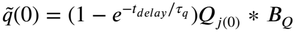 and 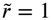. Facilitation then evolves slowly and shifts the landscape as a whole, while removal is quasi-stationary, equilibrating to the profile *R*_*i*_ of whichever state the amplitude occupies, with a mean path 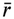 tracking the relaxation toward the expected state as *A* decays. Over the interval,

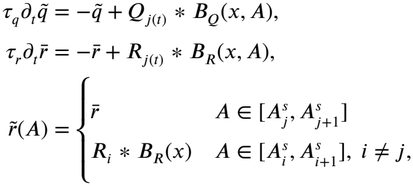

so that 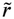 depends on both the instantaneous amplitude and the expected state, and

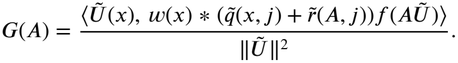

Integrating (10) over *t* ∈ (0, ∞) gives the mean escape time *T* (*A*_*i*_) as the solution of

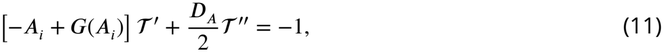

With 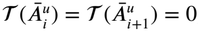, and the probability of escaping over either barrier follows as in ***Cihak and Kilpatrick (2024b***). We tune the thresholds so the baseline landscape favors decay.

This holds for transitions among the super-*θ*_1_ states. Subthreshold fluctuations can reignite a bump once the noise is large enough, and we treat them separately.

#### Bump reignition

Reignition requires the subthreshold activity to exceed *θ*_1_ somewhere. Because our noise filter is unimodal and von Mises-like, the peak height distribution has no closed form, and we obtain the crossing rate from Rice’s formula (***Adler and Taylor, 2007***) for the mean number of upcrossings of a fixed level by an ergodic stationary process. The expected number of maxima of *u* above *θ*_1_ per unit length is

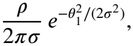

where *σ*^2^ = *ϵ* ∑ _*k*_ Ĉ _*k*_ is the variance at stationarity, *ρ*^2^ = *ϵ* ∑ _*k*_ *k*^2^ Ĉ _*k*_ is the roughness of the subthreshold field, and Ĉ _*k*_ are the modes of the spatial noise filter. At the noise levels used this density is small, so peaks are isolated rather than multiple, and treating them as a Poisson process with rate 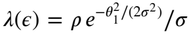, the expected number of superthreshold peaks on the ring, gives a mean time to reignite of 1/*λ*(*ϵ*), in units of the relaxation time of the activity.

#### The time-inhomogeneous chain

The transition rate matrix depends on the current amplitude distribution 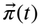, initialized with *π*_*i*_ = 1 at the amplitude state *A*_*i*_ reached by the end of the delay. We integrate forward in time with explicit Euler, updating the landscape at each step as the facilitation and removal profiles evolve, with rate matrix

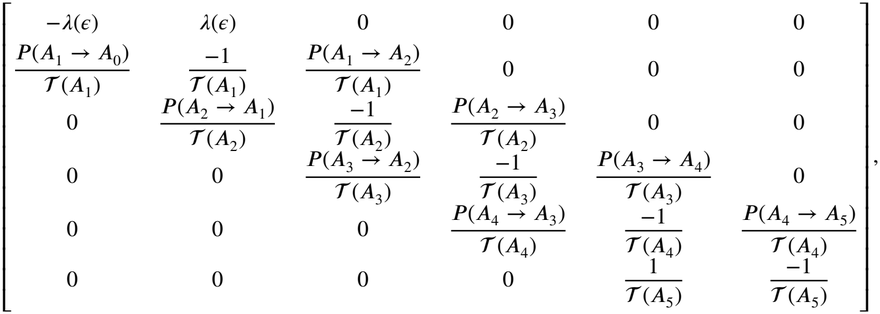

where escape from *A*_5_ can only be downward and escape from *A*_0_ only upward, at the reignition rate *λ*(*ϵ*) of the preceding section. Initializing a deterministic simulation of the next trial with the expected profiles of *q* and *r* at its onset predicts the bias the old memory imposes on the new.

For strong removal, the upper states can become instantaneous, meaning the amplitude may visit them but leave immediately, so the escape time is effectively zero. We then set the probability of that state to zero, reduce the matrix based on the instantaneous transition, and update only the remaining states.

## Author contributions

Conceptualization: HLC, ZPK. Methodology: HLC, ZPK. Software: HLC. Formal analysis and investigation: HLC. Visualization: HLC. Writing – original draft: HLC, ZPK. Writing – review and editing: HLC, ZPK. Supervision: ZPK. Funding acquisition: ZPK.

## Data availability

No new empirical data were generated for this study. The behavioral data of ***Pascucci et al. (2019)*** used for comparison are publicly available at https://doi.org/10.5281/zenodo.2544946.

## Code availability

Code for the full model, simulations, and the reduced description is available at https://github.com/cihakh/RememberToForget for reviewers. The code shall be archived at Zenodo once the paper is reviewed. The repository also contains the commands and functions used to process the data according to the methods described in ***Pascucci et al. (2019)***, run the *α*-*c* sweeps, and fit the pooled and individual bias curves, along with the resulting best-fit parameters and the commands used to generate figure panels.

